# Distinct and Common Motor and Auditory Predictive Correlates During Cue-Outcome Association Learning

**DOI:** 10.64898/2026.11.30.769874

**Authors:** Batel Buaron, Shlomit Ben-Ami, Roy Mukamel

## Abstract

The ability to predict the sensory consequences of movements is a crucial component of goal-directed behavior. A central question in predictive processing is whether the brain relies on a domain-general mechanism or whether modality-specific predictive mechanisms exist. We used EEG (n = 30) and a de-novo learning task to compare neural activity associated with learning motor-visual and auditory-visual associations. Participants learned to associate either button-presses or tones with corresponding visual stimuli presented 500ms later. With respect to learning, we find less negative EEG signal during the delay period, as the association between predictor and visual stimulus strengthened. While learning-related differences were found throughout the delay period in the motor condition, they were restricted to the first 300ms following cue presentation in the auditory condition, suggesting differential neural effects of learning across cues. In the time frequency domain, power in the beta frequency increased during learning for both cue modalities. Moreover, motor cues displayed lower power in the alpha and higher power in the beta bands relative to those elicited by auditory cues. Examining the visual P100 component, we show decreased amplitude for stimuli cued by motor vs. auditory cues throughout learning (sensory attenuation). These findings suggest that predictive signals preceding sensory outcomes are associated with partially distinct cue-dependent patterns of neural activity, that should be considered in future models of predictive coding and motor control.

## Introduction

The ability to predict future events is essential for successful behavior. For example, seeing lightning predicts that thunder and perhaps rain are soon to follow. Likewise, turning the faucet is a goal-directed action predictive of an ensuing stream of water. As these examples demonstrate, prediction of sensory events can arise from external sensory cues or purposeful behavior. However, how such predictions are represented by the nervous system and whether the two types of predictions share a common mechanism is not clear.

When performing an action, its kinetic variables represent physical properties of the expected sensory outcome (Horvath et al., 2018; Cao et al., 2020; Buaron et al., 2024). At the neural level, specific predictions about actions’ upcoming sensory consequences also reduce the amplitude of sensory evoked responses (for review see (Kilteni et al., 2025)). The forward model suggests that when an action is performed, an efference copy containing information about the action’s expected sensory consequences is sent from motor to sensory regions, modulating their activity and therefore reducing the amplitude of sensory reafferents (Miall and Wolpert, 1996; Wolpert and Flanagan, 2001). Compatible with the forward model, predictions of action outcome were found to be represented in neural activity preceding the stimulus-generating action (Reznik et al., 2018; Ody et al., 2023a), indicating an active maintenance of the expectation during action preparation. Moreover, outcome-dependent modulations of these signals was absent when no prediction about the properties of action outcome could be made (Gartner et al., 2025). Effects of action-outcome predictions were also found in pre-stimulus oscillatory activity, such that specific visuomotor expectations are reflected in pre-movement alpha and beta frequency bands (de Lange et al., 2013). While these studies mainly focus on well-established action-outcome expectations, it is not clear how such neural signatures of predictions develop during learning of new motor-sensory contingencies.

Predictions originating from external sensory sources were also found to modulate neural responses to sensory stimuli (Schroger et al., 2015). Sensory-based predictions about stimulus timing and identity usually reduce the amplitude of sensory evoked-responses (Vroomen and Stekelenburg, 2010; van Laarhoven et al., 2021; Buaron and Mukamel, 2026). Moreover, when information about an upcoming sensory event is available, neural activity reflects its expected sensory modality and specific stimulus features before the stimulus itself is presented (Kok et al., 2017; Bianco et al., 2019; Blom et al., 2020).

The predictive coding theory suggests that probabilistic models in the brain send their predictions to lower levels of the hierarchy and receive in return information about prediction errors (Friston, 2010). This theory suggests that many global theories of prediction, including the motor forward model, can be unified under one perceptive model. Although some studies directly compared between motor-sensory and sensory-sensory predictions, there is not a conclusive answer as to whether the two rely on distinct neural mechanisms. We have recently shown that learning to associate motor or visual cues with ensuing sounds results in a reduced auditory evoked-response, with similar reduction across modalities (Buaron and Mukamel, 2026). Other findings indicate that some signal aspects might still be unique to volitional motor-sensory predictions. For example, Ody et al. (2023a) showed that decoding stimulus identity was higher when it was preceded by a voluntary button press than by a passive finger movement, implying that motor predictions during voluntary movement influence sensory activity in a distinct manner.

In the current study, we compared neural activity during the learning process of motor-visual and auditory-visual associations using a de novo learning paradigm. Specifically, we examined EEG activity during a delay between predictive cues and their visual outcomes, as well as visual evoked responses, across cue modalities and learning stages. Similar learning-related neural modulations across cue modalities would be consistent with a domain-general predictive mechanism, whereas differences in these modulations would suggest that predictions based on voluntary actions vs. external sensory cues involve at least partially distinct neural processes.

## Methods

### Participants

Thirty-three participants were recruited for this study. All participants were healthy, right-handed and had normal hearing and normal or corrected to normal vision (all estimated by self-report). Participants were naïve to the purposes of the study. The study conformed to the guidelines approved by the ethical committee at Tel-Aviv University. All participants provided written informed consent to participate in the study and were compensated for their time by either course credits or $40. Data from three participants were discarded (one due to low performance on the task- see below, one due to technical problems in EEG recordings and one requested to terminate the study early), leaving data from 30 participants for the final analysis (9 males; mean age=24.47 ± 3.27 years, range 20-32). Sample size was determined based on our previous study (Buaron and Mukamel, 2026).

### Procedure

In this study, we examined how neural activity changes as the coupling between motor or auditory cues and subsequent visual stimuli is formed (Motor and Auditory tasks respectively). To this end, we recorded EEG signals while participants were engaged in a de-novo learning paradigm, in which they had to learn the coupling between cues and consequent visual stimuli (see (Buaron and Mukamel, 2026) for a similar design). Each experimental trial included a learning stage, in which participants were exposed to the coupling between 3 different cues and their associated visual outcome. The learning stage was immediately followed by an assessment stage in which the strength of learning was evaluated (see figure 1A). Throughout the experiment, participants were requested to fixate their gaze on the fixation cross to minimize eye-movement artifacts.

**Figure 1:**
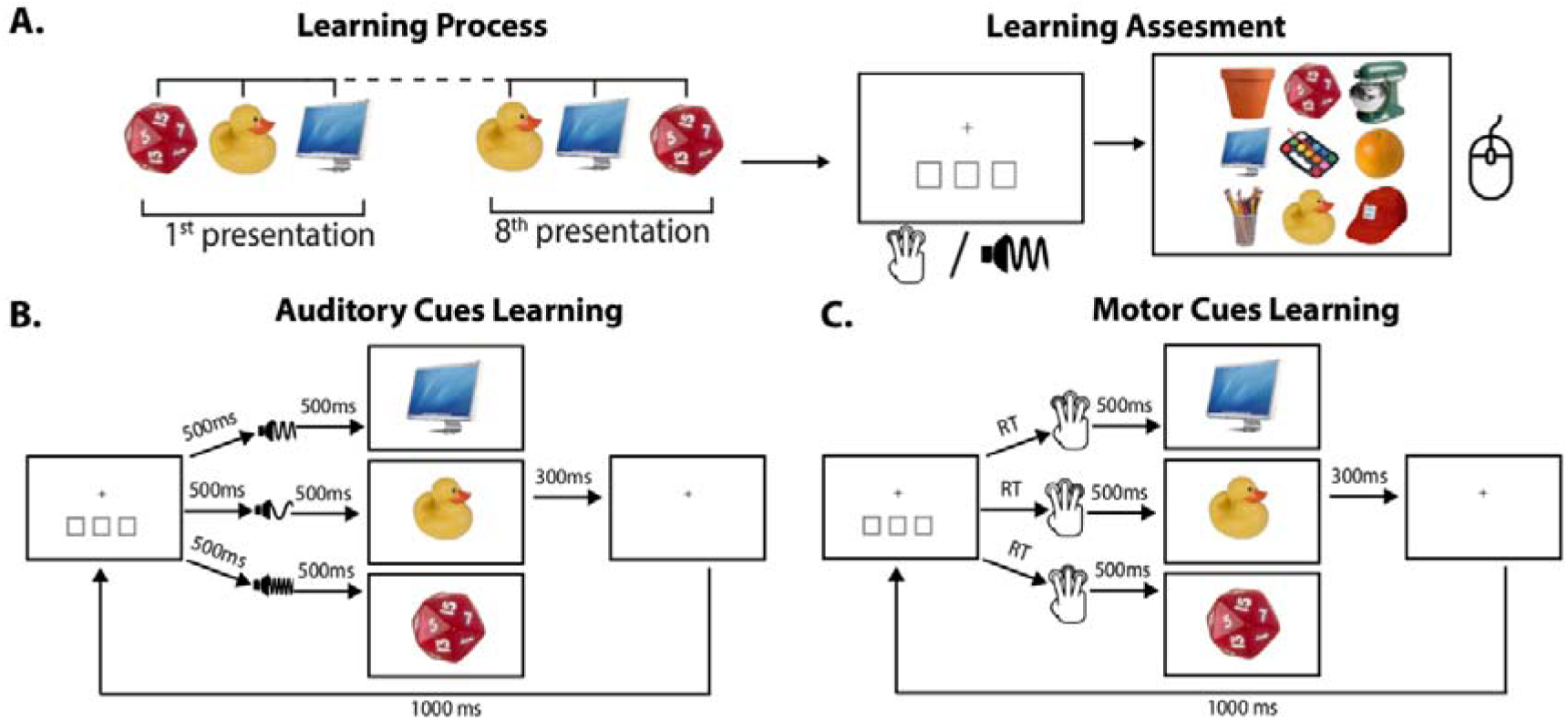
Experiment design. The actual experiment used a mix of images of faces and objects. Faces are not presented in the figure to avoid copyright issues. **A.** General timeline of a single learning trial. Each trial included a learning process (8 presentations of each cue-outcome coupling) followed by a learning assessment, in which participants must indicate the correct coupling between cue and outcome. **B.** Example of a tone-outcome in the learning process of the Auditory Cues condition. Participants heard one of three tones. 500ms following sound onset, the associated image appeared on the screen. **C.** Example of a press-outcome presentation in the learning process of the Motor Cues condition. Participants had to freely choose one of three buttons to press. 500ms following button press, the associated image appeared on the screen.

#### Learning stage

In the learning stage, participants were exposed to three different predictive cues exclusively coupled with three different visual stimuli. In the auditory task, these cues consisted of 300Hz, 600Hz and 1200Hz pure tones, all 100ms long with 15ms up and 15ms down ramping. In the motor task, the predictive event involved pressing one of three buttons on a keyboard using index, middle or ring finger of the right hand. In each learning trial, each cue was exclusively coupled with a specific visual stimulus. Visual stimuli in each learning trial were randomly selected, with the restriction of not repeating stimuli from the previous trial. Coupling between cue and outcome was fixed throughout the trial. Learning process consisted of 8 presentations of each cue-visual stimulus coupling (total of 24 presentations). Each coupling presentation started with the appearance of 3 rectangles arranged horizontally on the center of the screen. In the Auditory Cues task this was followed 500ms later by one of the three tones. In the Motor Cues task, participants pressed one of the three buttons, freely selecting which one to press with the limit that each button cannot be pressed more than 8 times during a given trial (buttons that reached this limit were marked as gray in the go screen and pressing them did not trigger a visual stimulus). In both conditions, the cue indicated the appearance of the coupled visual outcome 500ms later, presented for 300ms (see Figure 1B for the Auditory task and 1C for the Motor task). Unlike motor cues, that can be predictive of immediate or delayed outcome, sensory cues can only be predictive of delayed outcome. Therefore, we introduced this 500ms delay across both conditions. One second after visual stimulus offset the three rectangles reappeared on the screen, indicating the beginning of a new cue-outcome event. We kept this time gap between presentations to ensure the EEG signal returns to baseline.

#### Learning Assessment stage

In order to evaluate cue-outcome coupling, each learning stage was followed by a corresponding assessment stage, in which participants had to indicate the correct coupling between cue and visual outcome. In the Auditory Cues condition, participants heard one of the cueing tones and had to indicate the associated visual outcome from an array of 9 stimuli that appeared on the screen using the computer mouse. This was repeated for all three tones learned. In the Motor Cues condition, participants had to press one of the three buttons and then select the corresponding visual stimulus in a similar manner, repeated for all three buttons. Learning trials in which participants failed to indicate the correct association for any of the three cues were treated as error trials and were discarded from further analysis.

Participants performed 42 de-novo learning trials in each condition, each trial introducing a new association between three different cues (buttons/sounds) and three different visual outcomes. The visual stimuli dataset included 20 celebrity faces (10 males) and 20 everyday objects drawn from the “Massive Memory Unique Object Images” dataset (Brady et al., 2008) and from the “Big and Small Objects” dataset (Konkle and Oliva, 2012). All visual stimuli were 6.68°X 6.68°, the full dataset of images used in the study can be found in https://tinyurl.com/visualEEG. Order of conditions was counter-balanced across participants, such that half of the participants started with the Motor cues condition and then switched to the Auditory cues condition and the other half performed the experiment in reverse order.

Each condition was divided into 7 blocks of 6 de-novo learning trials. Each block started with a 5s fixation cross to minimize movement artifacts in the EEG signal. At the beginning of each Cue condition, participants performed 2 practice trials to verify they understand the task. During these practice trials, participants received feedback about their performance on each trial, showing a ’V’ if the participant responded correctly in the learning assessment, or an ’X’ if responded incorrectly. During the rest of the experiment, participants did not receive performance feedback immediately after every trial. Instead, they received feedback at the end of each block indicating the percent of correct trials they performed throughout the previous block. This was done to encourage participants to perform the task the best they can.

Participants with low accuracy (less than 50% correct in one of the Cue conditions) were excluded completely from analysis due to insufficient data (1 participant). The experiment was programmed using Psychtoolbox-3 (www.psychtoolbox.org) on MATLAB 2019b (The MathWorks, Inc., Natick, Massachusetts, United States). Sounds were delivered using E-A-RTONE GOLD pneumatic insert earphones, with a Creative Sound Blaster Aurora AE-5 sound card.

### EEG recording and pre-processing

EEG data were recorded using a BIOSEMI Active II 64-channel system (BioSemi, Amsterdam, the Netherlands). All electrodes were placed on the scalp using Electro-Cap according to the 10-20 system and referenced to common model sense (CMS) electrode with an additional drive right leg (DRL) electrode serving as the ground. EEG signal was recorded at a sampling rate of 256 Hz. Additional 4 channels were used to record activity related to ocular artifacts (one next to each eye, one above and one below the right eye) and 2 more channels placed on right and left mastoids served as offline reference channels. EEG data were analysed using MATLAB 2024b and EEGLAB toolbox, version 14.0.1 (Delorme and Makeig, 2004). The continuous data were re-referenced to the average of the mastoid channels and off-line filtered with a 0.05-40 Hz band pass filter (Hamming windowed sinc FIR filter, filter order 16896) as implemented in EEGLAB toolbox. We segmented the data into epochs covering the time window from -1000ms to 600ms relative to visual stimulus onset (time -500ms corresponds to Cue onset and 0ms correspond to associated visual stimulus presentation). For removing ocular artifacts, we used independent component analysis (ICA) as implemented in the EEGLAB toolbox. Ocular ICA components were identified by visual inspection and deleted from the global signal. Noisy trial epochs (exceeding ±100 µV range) at posterior and central channels were identified in the raw data and discarded from further analysis. EEG data was baseline corrected to -700 to -500ms prior to visual stimulus onset for delay period analysis and to -200 to 0 for visual P100 analysis.

### Time-frequency analysis

Time-frequency decomposition was conducted for frequencies in the 6-40Hz range.

The time-frequency decomposition was calculated using the EEGLAB toolbox, with a Morlet sinusoidal wavelet transformation initially set at 4 cycles, increasing linearly to 8 cycles at 40Hz. Data were baseline corrected to the time window between -800 to -500ms prior to visual stimulus onset. The data were decomposed with a frequency resolution of 0.34Hz and 200 time points. This analysis was performed separately for data from the first and last cue-outcome presentations, both in the Motor and Auditory Cues conditions.

### Statistical Analysis

The aim of the current study was to compare how motor and sensory predictive signals influence neural activity before and during processing of visual stimuli as the association is being learnt. To this end, we conducted separate analyses focusing either on the delay time (- 500 to 0ms), when participants expect a visual stimulus, and on a time-window representing stimulus processing (0 to 600ms). All analyses were conducted on data from posterior electrodes (O1, P3, P5, PO3, PO7, O2, P4, P6, PO4, PO8), generally related to processing visual stimulation. Electrodes were selected by examining whole brain topography at 100ms after visual stimulus presentation, collapsed across all stimulus presentations and cue types.

To examine signals related to expectation of stimulus presentation, we focused on the 500ms delay time between cue (-500ms) and visual stimulus presentation (0ms). During the first cue-outcome presentation in each trial, the participants had no knowledge about the visual outcome associated with each cue. By the last cue-outcome presentation, the participants formed an expectation of the upcoming visual stimulus associated with each cue. To examine learning-dependent expectation signals we compared the first and last cue-outcome presentations. First, to establish time windows that are relevant to expectation, we compared between the signals during the first and last cue-outcome presentations of the learning stage.

To analyse the data, we used a non-parametric cluster-based approach (Maris and Oostenveld, 2007). We first used Student’s t-test to compare between first and last (8^th^) stimulus presentation in each time point of the signal from -500ms (cue presentation) up to 300ms after stimulus presentation (p<0.05 uncorrected). This analysis revealed clusters in time in which such differences were significant. These clusters were then compared against a null cluster size distribution for significance, as described in Maris and Oostenveld (2007). Time-frequency clusters were detected using a similar non-parametric cluster-based approach.

Next, we used a 2 (Cue Type) X 8 (stimulus presentation) Repeated Measures ANOVA to directly compare between cue types across all learning presentations in significant clusters. This analysis was done separately for different time-windows and frequencies, based on the results from the cluster analysis. Additionally, in order to examine how visual evoked responses are affected by cue type and learning stage, a similar 2X8 Repeated Measures ANOVA was performed on the amplitude of the visual P100 ERP, defined by selecting the maximal signal value of each participant at 50-150ms after stimulus presentation. In all analyses, p-values of post-hoc analyses were corrected for multiple comparisons using Bonferroni-holm correction. In addition, data was corrected using Greenhouse-Geisser correction whenever violation of sphericity was found.

## Results

The current study focused on the influence of predictor type (Motor/Auditory) on neural signals preceding upcoming predicted visual events and how these signals change during the learning process of cue-outcome couplings. Overall, participants demonstrated very high performance in the learning assessment stage, with an average of 97.3% correct trials in the learning assessment task. Even though performance in both conditions was close to ceiling, when directly compared, we found an advantage of learning Motor-Visual associations (*M=*98.57% correct (41.4 trials), *SD*=0.31%) over learning Auditory-Visual associations (*M*=96.03% correct (40.33 trials)*, SD*=1.10; *t*(29)=2.25, *p*=0.03). Within participants the difference between conditions was on average 1.07 correct trials out of 42 trials in favor of the motor cues condition. Subsequent Bayesian analysis offers only an anecdotal support for an advantage of Motor-Visual association learning (BF(10)=1.70).

To examine neural signals related to expectation of stimulus presentation, we compared the amplitude of EEG signals during the first vs. last (8th) cue-outcome presentations in the time window between cue presentation (-500ms) up to 300ms after visual stimulus presentation. Using cluster-based analysis (see methods), we found 2 significant time clusters distinguishing between presentations in the Motor Cues condition: -500ms to - 242.19ms and -62.50ms to +74.22ms, in addition to a cluster between -218.75 to -97.66ms that approached significance (p=0.053 after correcting for multiple comparisons). For the Auditory Cues condition, we only found one significant cluster separating between the first and last cue-outcome presentation, ranging from -500ms to -175.78ms (see figure 2A for data and significant clusters).

**Figure 2:**
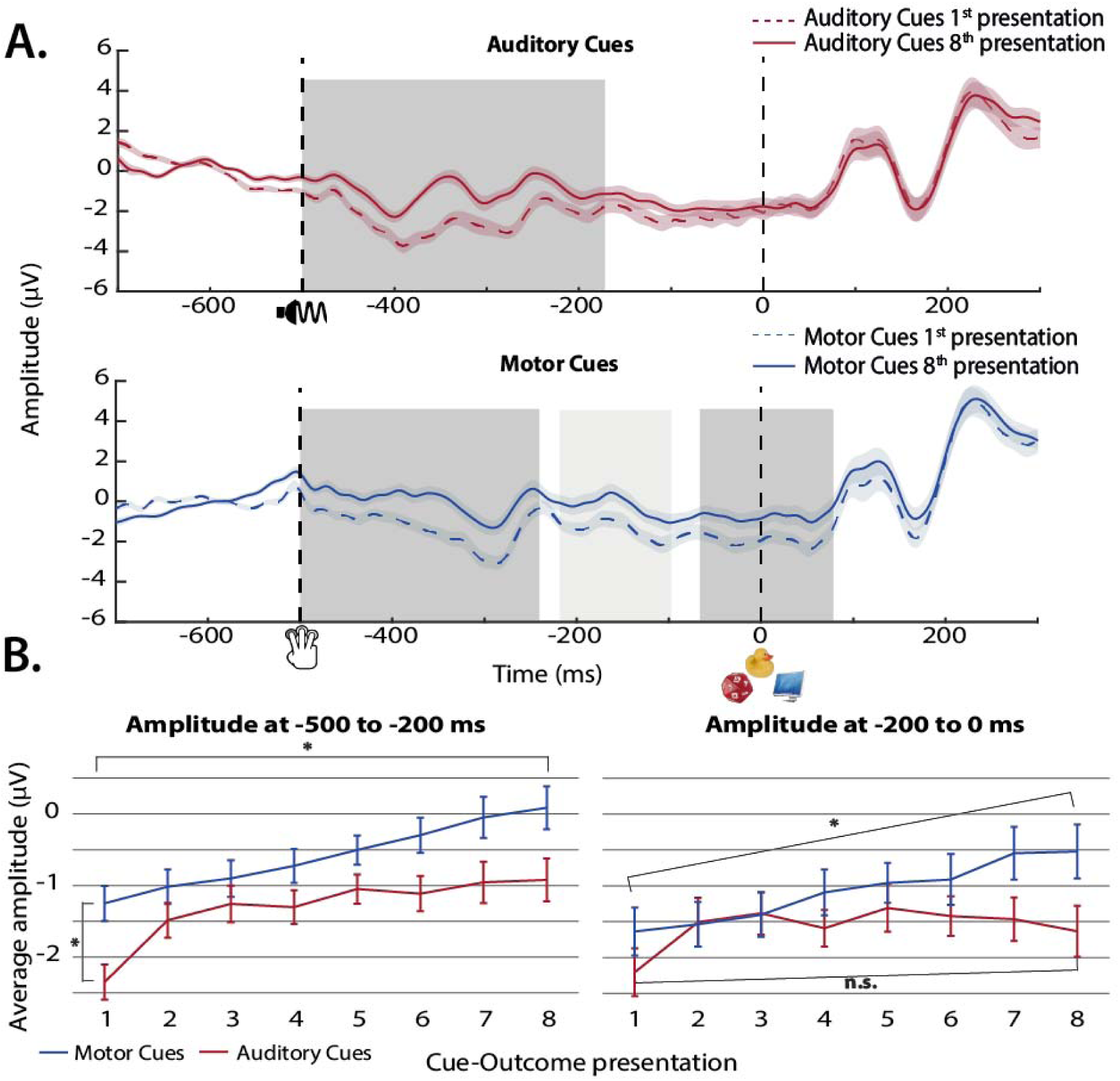
A. Time course of averaged EEG signal from posterior electrodes (O1, P3, P5, PO3, PO7, O2, P4, P6, PO4, PO8) between cue presentation (tone, top panel; button press, bottom panel; -500ms) and associated visual stimulus (0ms) during cue-outcome learning, relative to baseline (-700 to -500ms). Grey areas represent significant differences between 1^st^ and 8^th^ presentations: dark Grey-Clusters significant at p<0.05 (corrected for multiple comparisons), light Grey-Cluster significant at p=0.053 after correcting for multiple comparisons. **B.** Average signal amplitude across all presentation numbers in the early cluster (-500 to -200ms, left panel) and late cluster (-200 to 0ms, right panel), * p<0.05.

Next, we directly compared the effect of motor and auditory cues on delay-period activity in order to compare the learning process between cue types. To this end, we focused our analysis on the clusters that already showed sensitivity to learning. Based on the cluster analysis results, we divided the data into two time-windows: -500 to -200ms (early cluster; common across cue modalities) and -200 to 0ms (late cluster; unique to the motor cue condition), where 0ms is time of visual stimulus presentations. The measure we used for comparison was the average amplitude of the data within each time window. To examine the effect of both cue types and learning (presentation number) we used a 2 (Cue Type) X 8 (stimulus presentation) Repeated Measures ANOVA. For the early cluster (-500ms to - 200ms), we found a significant main effect of cue type, with Motor Cues (*M*=-0.58 *SD*=1.23 μV) eliciting a less negative responses than Auditory Cues (*M*=-1.31 *SD*=0.89 μV; *F(1,29)*=9.19 *p*=0.005). Not surprisingly given the previously described cluster analysis, we also found a significant main effect of cue-outcome presentation number (F(4.62,133.86)=22.46 p=1.58*10^-15^), with signal amplitude becoming less negative as learning progresses (see left panel of figure 2B for data across all presentations). Post-hoc analysis on this comparison reveals that this effect is driven by significant differences between the 1^st^ and 2^nd^-8^th^ presentations, 2^nd^ and 5^th^-8^th^ presentations, 3^rd^ and 7^th^ and 8^th^ presentations and 4^th^ and 7^th^ and 8^th^ presentations (maximal p in all significant comparisons=0.007). Finally, we found a significant interaction between Cue-Type and Cue-Outcome presentation (*F(7,203)*=2.28 *p*=0.03). Post-hoc analysis reveals that this interaction effect is driven by a difference in the rate of signal decrease during learning between cue types, such that the earliest significant difference from 1^st^ presentation was found already in 2^nd^ presentation in the auditory condition (*p*=4.15*10^-4^) and only in the 5th presentation in the motor condition (*p*=0.006; see left panel of figure 2B for full data).

Using the same type of analysis on data from the later cluster (-200 to 0ms), we found a significant main effect of cue-outcome presentation number (F(4.99,144.66)=4.67, p=5.62*10^-4^), as can be expected from the aforementioned cluster analysis for motor cues.

Post-hoc analysis on this comparison reveals that this effect is driven by significant differences between the 1^st^ and 5^th^-8^th^ presentations (maximal p in all significant comparisons=0.004). We also found a significant interaction between Cue-Type and Presentation number (*F(7,203)*=2.66 *p*=0.01). Post-hoc analysis reveals that this interaction effect is driven by a decrease in signal amplitude in the Motor Cues condition during learning (significant post-hoc comparisons were between the 1^st^ and 7^th^-8^th^ presentations and the 2^nd^ and 7^th^-8^th^ presentations, maximal p in all significant comparisons=0.02), while signal amplitude remains similar during learning in the Auditory cues condition (no significant differences between any cue-outcome presentations, minimal p value=0.08 when comparing between the 1^st^ and 6^th^ presentations; see right panel of Figure 2B). We found no main effect of cue type, with similar amplitudes for Motor (*M*=-1.08 *SD*=1.57 μV) and Auditory cues (*M*=-1.57 *SD*=1.49 μV) during this time-window (*F(1,29)*=2.72, *p*=0.11).

Next, we used time-frequency decomposition to further examine the influence of cue-outcome predictions on neural oscillation power in the different frequency bands. Similar to the evoked responses analysis, we used cluster analysis in the time-frequency domain comparing the 1^st^ and the 8^th^ cue-outcome presentation separately for Motor and Auditory cues. In both cue types, we found a significant cluster distinguishing between the 1^st^ and 8^th^ presentations at beta frequencies (15-30Hz), starting ∼200ms before visual outcome presentation up to ∼200ms after, such that the power of beta oscillations is higher in the 8^th^ presentation (see bottom row in figure 3A). To further examine this time-frequency cluster, we conducted a 2 (cue type) X 8 (presentation number) RM-ANOVA on the average power and found a main effect of cue-type, with higher beta power for Motor Cues (*M*=0.39 *SD*=0.31 dB) vs. Auditory Cues (*M*=0.13 *SD*=0.38 dB; F(1,29)=16.18, p=3.76*10^-4^). We also found a main effect of presentation number, with beta amplitude increasing during learning (F(7,203)=16.97 p=1.38*10^-17^), as can be expected from the original cluster analysis. Post-hoc analysis on this main effect of learning reveals that it is driven by a significant difference between the 1^st^ and the 7^th^-8^th^ presentations, the 2^nd^ and the 6^th^-8^th^ presentations, the 3^rd^ and the 7^th^-8^th^ presentations, the 4^th^ and the 7^th^-8^th^ presentations, and between the 5^th^-7^th^ and the 8^th^ presentation (minimal significant p value in all comparisons=0.048). Importantly, we did not find a significant interaction effect between cue type and presentation number (*F(7,203)*=1.01, *p*=0.43; see left panel of Figure 3B for full data across presentations).

**Figure 3:**
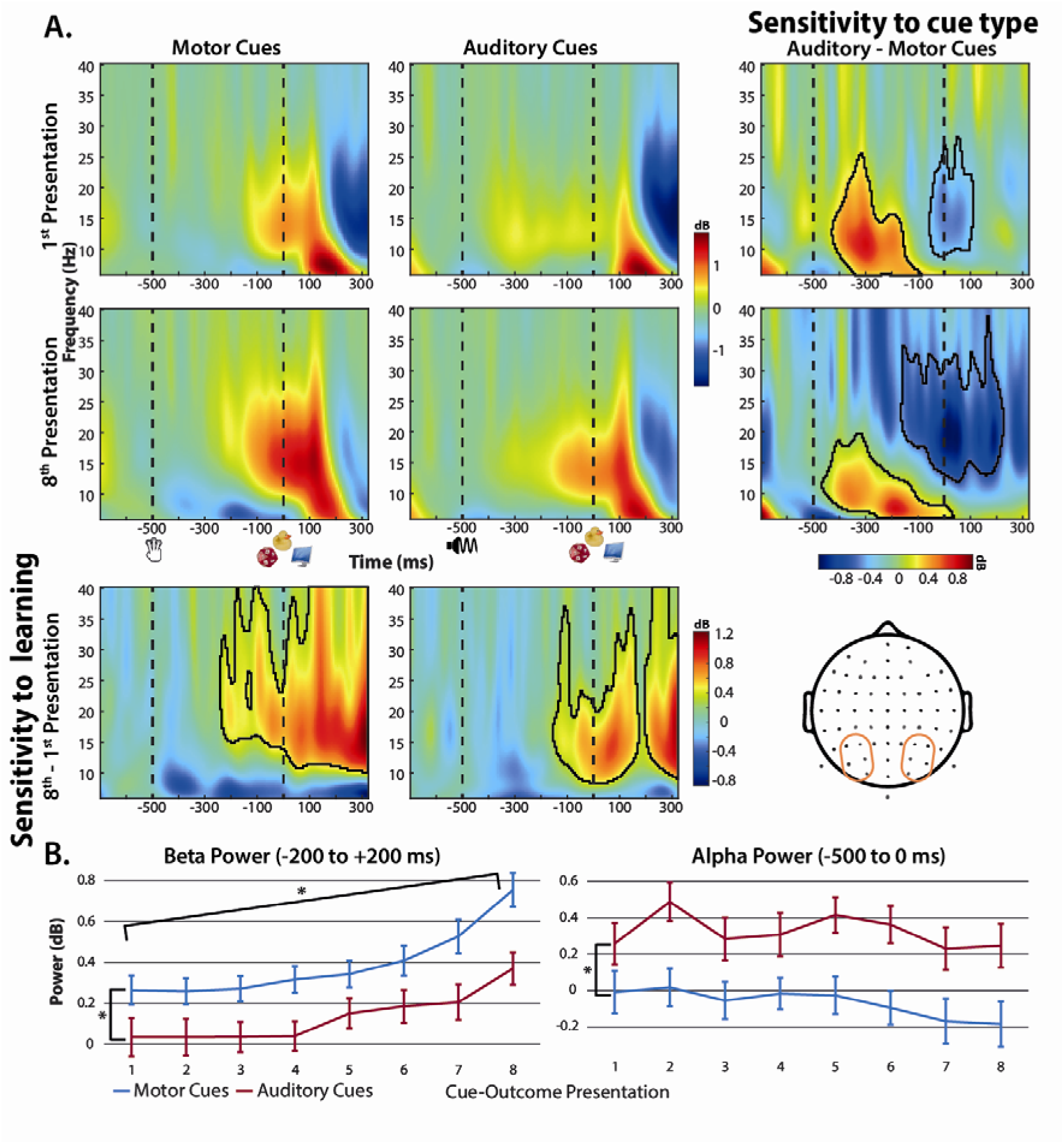
A. Time-frequency analysis for Motor (left column) and Auditory (middle column) cue-outcome presentation relative to baseline -800 to -500ms. Top row represents the first cue-outcome presentation and middle row represent the last (8^th^) cue-outcome presentation. Bottom row- difference between presentations (8^th^ – 1^st^) for Motor (left) and Auditory (right) cues. Right column- difference between Motor and Auditory cues within 1st (top) and last (middle panel) presentations. Areas marked in black contour represent significant clusters. Bottom right image represents the electrodes used for this analysis. **B.** Average Beta power across presentations in the significant learning cluster (-200 +200; left), and alpha power in the significant Cue-type cluster (-500 0; right), * p<0.05.

In addition to examining prediction related signal, we also looked for clusters in the time-frequency domain distinguishing between the different cues (Motor/Auditory). We found that the alpha frequency band during the delay period (-500 – 0ms) had higher power in the Auditory vs. Motor cues condition (see right column of figure 3A). Further examining the power in this frequency band using 2X8 RM-ANOVA, we found a significant main effect of cue type, with lower alpha power for Motor cues (*M*=*-*0.07 *SD*=0.47 dB) than for Auditory cues (*M*=0.32 *SD*=0.53 dB; F(1,29)=27.79 p=1.19*10^-5^), as can be expected from the cluster analysis. We found a trend toward a significant effect of presentation number (F(4.88,141.54)=2.25, p=0.054), however post-hoc comparisons for this effect reveal no significant pairwise comparisons after correcting for multiple comparisons. Comparisons approaching significance were between the 2^nd^ and the 7^th^ and 8^th^ presentations (both p=0.054), suggesting a trend towards a decrease in alpha amplitude during learning. We did not find an interaction effect between cue-type and presentation number (*F(7,203)*=0.57, *p*=0.78; see right panel of figure 3B for full data). Overall, this pattern of results suggests that while beta power prior to stimulus presentation represents information about both the cue type and the level of cue-outcome coupling, alpha power represents information about the cue type regardless of coupling experience.

Finally, in addition to the delay-period, we also examined the influence of cue type (Motor/Auditory) and presentation number on the amplitude of the visual evoked responses. To this end, we focused on the P100 component in posterior electrodes (see figure 4 for signal topography) and used a 2 (Cue Type) X 8 (coupling presentation) RM ANOVA. We found a significant main effect of cue type, with less positive evoked responses when preceded by a Motor cue (*M*=3.77μV *SD*=3.18μV) than evoked responses to the same visual stimuli preceded by an Auditory cue (*M*=4.43μV *SD*=3.14μV; *F*(1,29)=9.69 *p*=0.004), consistent with the sensory attenuation effect (but commonly reported for immediate action-outcome contingencies). We also found a main effect of presentation number, with the amplitude of the P100 component decreasing as learning progressed (*F(4.3,124.6)=* 2.63, *p*= 0.03; see figure 4A for visual ERPs and 4B for mean evoked response amplitude across all presentations and cues). Post-hoc analysis reveals these presentation-dependent effects are driven by significant differences between the first vs. the 7^th^ and 8^th^ (last) cue-outcome presentations (1^st^ vs. 7^th^ *t*(29)= 3.38 *p*=0.02, 1^st^ vs. 8^th^ *t*(29)= 3.65 *p*=0.01). We did not find an interaction between Cue Type and presentation (*F*(7.203)=1.58, *p*=0.14), indicating that the learning process does not significantly change the difference between Motor and Auditory cues. Finally, to directly examine whether a sensory attenuation can be found irrespective of previous experience, we focused on the P100 amplitude in the first cue-outcome presentation, before any specific cue-outcome association was formed. Direct comparison of the P100 amplitude of the Motor and Auditory Cues conditions in the first presentation still revealed a significant sensory attenuation effect (Motor Cues: *M*=4.01 *SD*=3.27; Auditory Cues: *M*=5.05 *SD*=3.54; *t*(29)=3.84, *p*=6.11*10^-4^). Taken together, these results suggest that although experience affects the amplitude of the P100 component of the evoked response, it does not affect the magnitude of sensory attenuation, which is found even when no coupling with a particular visual stimulus was available.

**Figure 4:**
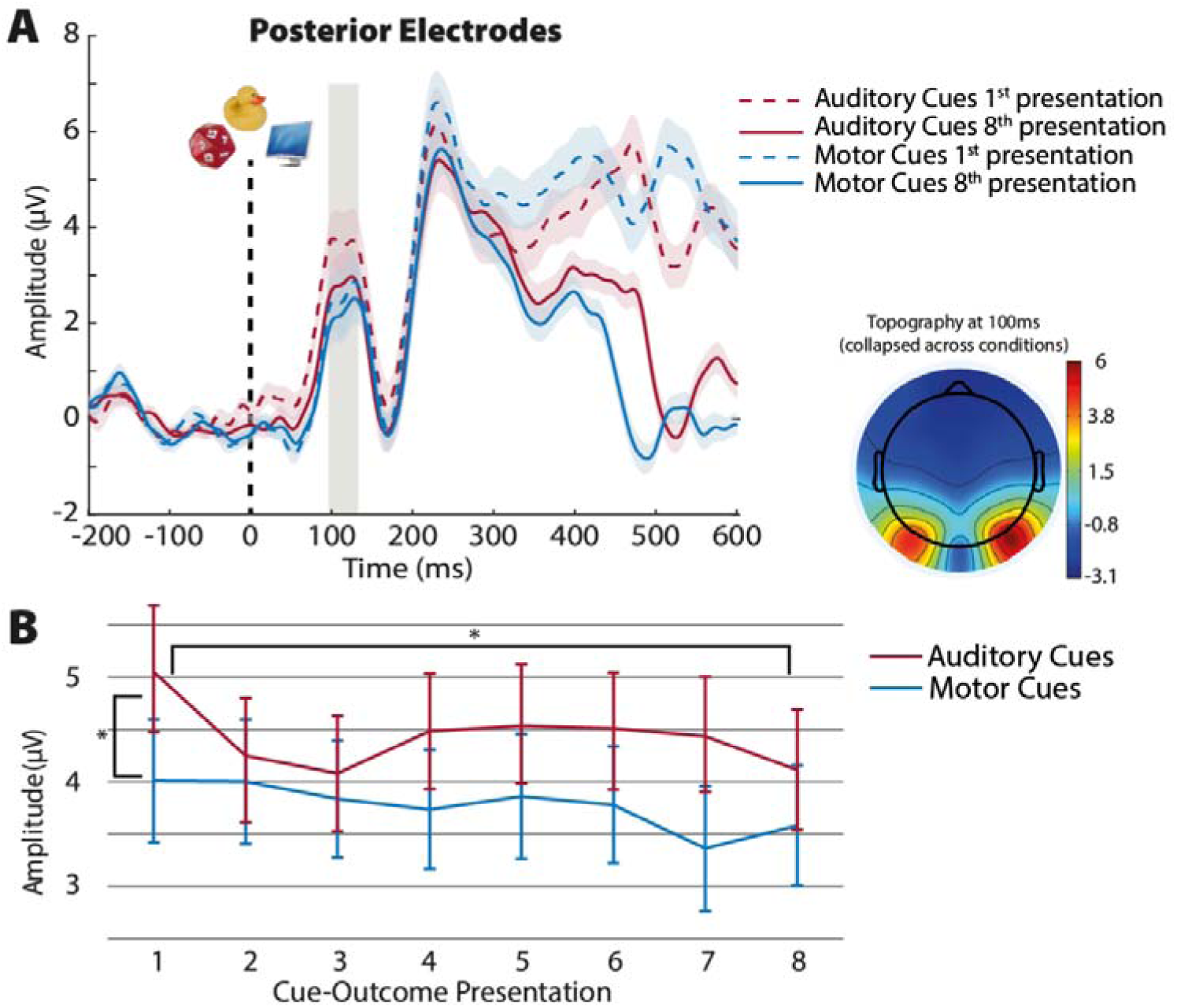
A. left panel**-** Visual evoked responses relative to baseline -200 to 0ms. Red lines – visual stimuli cued by a tone, blue lines – visual stimuli cued by a button press. Dashed line represents the first cue-outcome presentation, solid lines the last (8^th^) presentation during learning. Gray area represents analysed ERP (P100). Right panel**-** signal topography at +100ms. **B** averaged P100 amplitude across presentations during learning Motor-Visual (blue) and Audio-Visual (red) couplings, * p<0.05.

## Discussion

In the current study, we examined how learning of motor and auditory predictions shape EEG signals during and after the expectation period between cue and stimulus presentation. Overall, we show that EEG signal during the delay period becomes gradually less negative as cue-outcome coupling is strengthened. In the motor condition, experience shaped almost the entire 500ms delay period between press and visual stimulus, while experience shaped only the first 300ms from auditory cue onset. In the time-frequency domain, cue-outcome coupling was associated with increased oscillation power in the beta frequency (15-30Hz). In addition, we found that visual P100 amplitude decreases with cue-outcome association, with a similar decrease for both cue types. Irrespective of cue-outcome association level, we found significant differences across cue types. Motor cues were associated with suppressed (closer to zero) signal amplitude both during the delay period and for the P100 visual-evoked response (compatible with sensory attenuation). In the time-frequency domain, motor cues were associated with increased power in the beta and reduced power in the alpha (8-12Hz) frequency domains relative to auditory cues. These results highlight both shared and unique mechanisms across motor and non-motor predictive cues.

Our results point to cue-type differences in the time window that is sensitive to experience with associated visual outcome. Although visual outcomes were identical across cue conditions, learning-related neural modulations in the auditory condition were restricted to 300ms following sound presentation, while in the motor condition learning-related modulations persisted until stimulus presentation (500ms later). The results of a sustained representation of action-related predictions agree with previous results in the auditory modality. Using MEG, we have previously shown elevated activity in auditory cortex during a delay period between a button-press and sound, but not between a visual cue and sound (Reznik et al., 2021). Previous studies have shown that associating an auditory stimulus with an upcoming sensory outcome influence the auditory processing for up to 300ms (Herbst and Obleser, 2017; Fishman et al., 2021; Greco et al., 2024; Nagy et al., 2026), suggesting that learning-related activity following auditory cues might be associated with processing of the predictive cue itself.

The experience-dependent differences we found during the delay period between the motor and auditory cues are compatible with theories suggesting that motor predictions are distinct from external sensory predictions (Schroger et al., 2015). Importantly, the difference between motor and auditory cues in learning-related neural activity cannot be explained by difference in learning levels since only trials in which participants correctly learned the cue-outcome association were used for analysis, and overall learning performance was close to ceiling for both cue modalities. These findings imply that while motor and sensory predictions may rely on shared computational principles, as suggested by the predictive coding theory (Friston, 2010), their neural implementation may not be equivalent.

With respect to oscillations, our results show that beta power around the time of outcome presentation increased with learning for both cue types. Previous studies have pointed to a representation of predictions in beta frequency both for motor (Kilavik et al., 2013; Ghilardi et al., 2023; Job et al., 2026) and non-motor (van Pelt et al., 2016; Auksztulewicz et al., 2017; Turner et al., 2024) predictions. The current study extends these findings by directly comparing between motor and sensory predictions. Although previous studies report a representation of predictions also in the alpha band (Mayer et al., 2016; Herbst and Obleser, 2017), we did not find significant alpha power changes across learning for both predictor types. This discrepancy may reflect differences in the experimental paradigms. For example, While previous studies examined the effects of temporal predictability (Herbst and Obleser, 2017) or that of stimulus identity (Mayer et al., 2016), the current study focused on the formation of new cue-outcome associations, with predictable stimulus timing.

An advantage of using de-novo learning in the current study was that it allowed us to examine how cue-outcome associations develop and compare this process across different cueing modalities. This approach is different from commonly used paradigms that manipulate predictions by modifying the probabilistic relation between cues and outcomes (Fishman et al., 2021; Thomas et al., 2024). Our de-novo learning approach enables exploring the formation of prediction signals during the learning process itself rather than differences after learned associations have been established. Another advantage of our design is the introduction of a delay between cue and visual outcome. Previous studies comparing motor cues with passive presentation of stimuli mainly focused on evoked-responses of sensory outcome (Lange, 2011; Weiss and Schutz-Bosbach, 2012; Buaron and Mukamel, 2026).

Although these studies demonstrate how actions influence sensory processing, sensory evoked-responses provide limited information about the predictive signals preceding sensory stimulation. In contrast, studies examining sensory-based predictions have established that neural activity during a cue-outcome interval can reflect learned expectations about upcoming stimuli (Kok et al., 2017; Fishman et al., 2021; Greco et al., 2024), since in the case of sensory cues a temporal delay is imperative for the cue to have any predictive value. By introducing an equivalent delay following both cue types, the current study allows us to directly compare the temporal dynamics of anticipatory neural activity as motor-sensory and sensory-sensory associations are learned.

In addition to the development of cue-outcome associations, our design also allowed us to examine sensitivity of stimulus processing to motor vs. non-motor cue types. A well-established phenomenon in the motor literature is that actions reduce the amplitude of neural evoked responses of their sensory consequences (the sensory attenuation effect; (Horvath, 2015; Kilteni et al., 2025)). Motor control theories commonly explain this effect by predictive signals linking actions and sensory outcome (Miall and Wolpert, 1996). While some studies report that the sensory attenuation effect is reduced when introducing a temporal delay between cue and outcome (Blakemore et al., 1999; Elijah et al., 2016; Pinheiro et al., 2019) other studies find sensory attenuation even for delays of up to 1000ms (Bäß et al., 2008; Lange, 2011; Klaffehn et al., 2019). In the current study we find an attenuation effect after a 500ms delay between action and visual outcome. Moreover, we show that the amplitude of the sensory attenuation effect is invariant to prediction level, with significant sensory attenuation found already at the first presentation of action-outcome coupling, suggesting that the sensory attenuation does not depend on specific stimulus identity predictions.

Our results also expand the current literature on visual sensory attenuation. While sensory attenuation is consistently reported for auditory (Baess et al., 2011; Weiss et al., 2011; Horvath, 2015; Buaron and Mukamel, 2026) and tactile stimuli (Schafer and Marcus, 1973; Blakemore et al., 1998; Kilteni and Ehrsson, 2020), reports in the visual modality are inconclusive. Although most studies describe an influence of action on visual processing, some studies report sensory attenuation (Schafer and Marcus, 1973; Mifsud et al., 2018; Ody et al., 2023b; Ayatollahi et al., 2026) and others sensory enhancement of the visual evoked responses (Hughes and Waszak, 2011; Mifsud et al., 2016; Csifcsak et al., 2019). Although the reason for such discrepancies is unclear, they may arise from different experimental parameters. While there is a relative agreement in the literature about the type of auditory and tactile stimuli used for experiment, as well as the components and electrodes analysed, there is less consensus in the visual domain. Moreover, stimuli with different visual properties may engage visual circuits with different topographic representations in EEG, making it harder to select common analysis location across studies. It is an open question whether stimulus parameters account for the more variable results reported in the visual modality.

The current results also show that the level of cue-outcome association influences the magnitude of the P100 evoked-response, such that as association level increasesP100 amplitude decreases. This is in agreement with previous studies showing that motor (Schroger et al., 2015) and non-motor predictions (Vroomen and Stekelenburg, 2010; Pinto et al., 2019; van Laarhoven et al., 2021) attenuate sensory responses for predicted stimuli. The lack of interaction between cue-type and magnitude of evoked-response suggests that this decrease in amplitude across learning is similar for both cues. These results are in agreement with our previous work in the auditory modality (Buaron and Mukamel, 2026), and together suggest separate effects for prediction and motor engagement.

In conclusion, the current results suggest that motor and sensory predictions are associated with distinct temporal patterns of neural activity during anticipation of visual outcomes. Despite successful learning of cue-outcome associations in both conditions, learning-related ERP modulations had different temporal windows, with sustained activity following motor cues and more transient activity following auditory cues. At the same time, both cue types showed a learning-related increase in anticipatory beta power and attenuation of visual evoked responses as the associations were acquired, suggesting that some neural signatures of predictive processing may still be shared across modalities. Together, these results point to both distinct and common effects of motor and non-motor predictions which should be considered in future models of predictive coding and motor control.

## Acknowledgements

This research was supported by the Israel Science Foundation (grant No. 3157/25 to R.M.). The authors thank all lab members for their constructive comments and fruitful suggestions.

## Notes

### Competing Interest Statement

The authors have declared no competing interest.

